# Dissecting the mercury-induced nitro-oxidative signaling cascade in *Arabidopsis thaliana* cells

**DOI:** 10.64898/2026.11.30.768797

**Authors:** Francesco Cosenza, Francesca Messina, Safieh Fakhari, Francesca La Bella, Davide Pacifico, Roberto De Michele

## Abstract

Mercury (Hg) is a major environmental contaminant that can accumulate in edible plant parts, representing a serious risk for human health. Despite its toxicity, the mechanisms driving the Hg-induced nitro-oxidative cascade remain poorly understood. Here, we used *Arabidopsis thaliana* cell suspension cultures to investigate this cascade, evaluating cell death and the accumulation dynamics of four reactive oxygen and nitrogen species (ROS/RNS), and dissecting the underlying mechanisms using scavengers. Hg exposure induced a dose- and time-dependent increase in cell death, accompanied by a hierarchical temporal pattern of ROS/RNS accumulation, with NO peaking first, followed by ONOO^-^, H_2_O_2_, and O_2_^·-^. Across the time course, ROS accumulation was more closely associated with cell death than RNS accumulation. Through scavenger-based dissection, neither RNS proved to be a necessary mediator of cell death, while O_2_^·-^ emerged as a plausible candidate acting as an early effector for the Hg-induced cell death. These results provide a temporal and functional characterisation of the nitro-oxidative cascade triggered by Hg in plant cells, offering a foundation for future mechanistic studies.

## 1. Introduction

Heavy metal pollution in agricultural soils is a major environmental concern. Heavy metal uptake by plants not only negatively affects growth and yield (Viswanathan and Nagella, 2026), but also lead to their accumulation in edible parts, representing a serious risk for human health (Khan *et al*., 2015).

Among heavy metals, mercury (Hg) is a major contaminant. Although Hg can be mobilized from natural sources, anthropogenic activities are by far the main source of Hg contamination (Driscoll *et al*., 2013). Furthermore, global Hg emissions increased by 330% over the past decades (Qiu *et al*., 2025). Depending on its chemical form, Hg can easily spread throughout the environment and persist in cultivated soil or water bodies (Wu *et al*., 2024). In the atmospheric phases Hg is mainly present as elemental Hg (Hg^0^), which can be transported on a global scale and undergo deposition processes (Luo *et al*., 2023). Once deposited, it can form cationic Hg (Hg^2+^). Hg^2+^ can bind to soil particles and form complexes with several ligands such as chloride (Cl^-^), hydroxide (OH^-^), and sulfur-containing functional groups (O’Connor *et al*., 2019). Through methylation, Hg^2+^ can be converted into methylmercury (CH_3_Hg^+^), which is one of the most toxic Hg forms, with high bioaccumulation potential along the food chain (Meyer *et al*., 2023). Finally, Hg can be available in various organic forms (Wu *et al*., 2024).

Hg uptake by plants and translocation strongly depend on its chemical form. Hg^2+^ is absorbed by roots where it tends to be accumulated, with only a limited fraction reaching the shoots (Chen and Yang, 2012). However, the mechanism driving Hg^2+^ uptake remains unclear: it has been proposed that Hg^2+^ may enter root cells through transporters for other divalent cations such as Fe^2+^, Cu^2+^, or Zn^2+^ (Patra and Sharma, 2000; Esteban *et al*., 2008), but to date no plant specific Hg^2+^ transporter has been unambiguously identified (Uraguchi *et al*., 2022). Most root-retained Hg is bound to the cell wall, largely because Hg^2+^ tends to precipitate with anionic compounds, which limits its symplastic mobility (Hussein *et al*., 2007). Shoot Hg accumulation, by contrast, is driven mainly by direct foliar uptake of atmospheric Hg^0^ rather than root-to-shoot translocation (Patra and Sharma, 2000; Feinberg *et al*., 2022). Thus, despite its limited symplastic mobility, Hg can have a broad-range distribution throughout the plant. Once inside the cell, Hg^2+^ is largely chelated by phitochelatins: *Arabidopsis thaliana* mutants unable to synthesize phytochelatins or glutathione failed to accumulate Hg-phytochelatin complexes (Carrasco-Gil *et al*., 2011). A similar mechanism had been previously described for Cd^2+^ (De Michele *et al*., 2009).

In plants, heavy metal stress induces the activation of several reactive oxygen and nitrogen species (ROS and RNS). Reactive species highly differ in reactivity, diffusion capacity, and half-life and act often in an interconnected network. Among ROS, superoxide anion (O_2_^·-^) is generated as part of the electron transport chain of chloroplasts, mitochondria and peroxisomes and by plasma membrane NADPH oxidases (Mittler *et al*., 2022; Sandalio *et al*., 2023b). Under non-stress conditions, O_2_^·-^ is constantly produced but rapidly dismutated by superoxide dismutase (SOD) into hydrogen peroxide (H_2_O_2_). H_2_O_2_ is also directly produced by peroxisomes through photorespiration and fatty acid β-oxidation, where it is primarily scavenged by catalase (Corpas *et al*., 2017). In addition, H_2_O_2_ can also be generated in the apoplast, mainly via plasma membrane NADPH oxidases, where it plays a key role in stress signaling (Petrov and Van Breusegem, 2012). Compared to O_2_^·-^, H_2_O_2_ has a longer half-life and can diffuse through aquaporins and oxidize cysteine residues, thereby also acting as a redox signal (Sandalio *et al*., 2023b). The hydroxyl radical (·OH) has the shortest half-life among ROS species yet causes immediate damage at the site of formation (Demidchik, 2014; Sandalio *et al*., 2023b). Under stress conditions, such as heavy metal exposure, the physiological balance between ROS levels and scavenging activity can be disrupted, leading to ROS overaccumulation (Mittler *et al*., 2022; Sandalio *et al*., 2023b). Thus, depending on the species involved and their concentration, ROS can either cause oxidative damage or act as redox signals.

Nitric oxide (NO) is the central RNS signaling molecule. Unlike animals, no nitric oxide synthase (NOS) ortholog has been so far identified in plants (Sandalio *et al*., 2023b). NO is mainly generated by the reduction of nitrate by cytosolic nitrate reductase, with nitrite as intermediate molecule (Rockel *et al*., 2002; León and Costa-Broseta, 2020). However, pathways involving NOS-like activity have been proposed to be active in plants (Barroso *et al*., 1999; Kolbert *et al*., 2019). NOS-like activity has been observed in peroxisomes (Sandalio *et al*., 2023a). More recently, it was observed that NO production might originate from oximes and flavins through a peroxidase-catalysed reaction (López-Gómez *et al*., 2024).

However, the origin of NOS-like activity and the regulation of NO metabolism in plants remain open questions.

NO and O_2_^·-^ react to form peroxynitrite (ONOO^-^), an RNS; the reaction occurs at a rate of 4– 16 × 10□ M⁻¹s⁻¹, which is about three-fold faster than the O_2_^·-^ SOD-mediated dismutation (Delledonne *et al*., 2001; Arasimowicz-Jelonek and Floryszak-Wieczorek, 2011). However, it is still not clear if in plants ONOO^-^ formation is a driver of cell death. In soybean cells, during oxidative stress, death mainly depended on NO interacting with H_2_O_2_ rather than O_2_^·-^, while ONOO^-^ up to 1 mM did not kill cells (Delledonne *et al*., 2001). In *A. thaliana*, ONOO^-^ up to 3 mM did not have lethal effect on cells (Romero-Puertas *et al*., 2007). A similar pattern was observed in barley, where, in root tips, during Cd-induced oxidative stress, ONOO^-^ appeared as product of detoxification as result of scavenging activity of NO on O_2_^·-^ (Demecsová *et al*., 2019). On the other hand, another study in *A. thaliana* showed that ONOO^-^ scavenging limited hypersensitive cell death (Alamillo and García-Olmedo, 2001). A similar trend was observed in olive cells, where the scavenging of endogenous ONOO^-^ reduced programmed cell death (Serrano *et al*., 2012). Thus, the mechanisms regulating ONOO^-^ toxicity in plants have not yet been fully elucidated (Arasimowicz-Jelonek and Floryszak-Wieczorek, 2011). The outcome of the ROS/RNS network triggered by oxidative stress in plants can vary considerably depending on several factors such as species, tissue, dose, and the type of stress involved (Del Río, 2015; Giulietti *et al*., 2024).

Although heavy metal induced oxidative stress can have severe consequences for plant biology, the underlying nitro-oxidative cascade has been characterised in detail almost exclusively for Cd^2+^. In *A. thaliana* suspension cultures, Cd^2+^ exposure triggered a rapid rise of NO levels, followed by H_2_O_2_ accumulation that preceded cell death by about 24h; the inhibition of NO synthesis partially prevented both H_2_O_2_ accumulation and mortality, indicating the NO is required for Cd-induced cell death (De Michele *et al*., 2009). However, the mechanisms driving nitro-oxidative cascades caused by other heavy metals remain poorly understood.

The nitro-oxidative cascade triggered by Hg has been scarcely dissected. In *Medicago sativa* the Hg-driven oxidative burst was stronger and faster than Cd, with increased growth inhibition (Ortega-Villasante *et al*., 2005) and higher H_2_O_2_ accumulation (Ortega-Villasante *et al*., 2007). Furthermore, the antioxidant enzymatic activity under Hg-induced compared to Cd-induced stress suggests a metal-specific response: in *M. sativa*, Cd enhanced glutathione reductase activity, while Hg inhibited it, both in vitro and in vivo (Sobrino-Plata *et al*., 2009). The role of NO under Hg stress has also been examined: exogenous NO was shown to reduce Hg accumulation and its oxidative damage, but the dynamics of endogenous NO remain unexplored (Ahmad *et al*., 2021). Therefore, a systematic dissection of the Hg driven nitro-oxidative stress is still lacking.

To address this gap, plant cell cultures represent a suitable system to study the fast dynamics occurring during heavy metal-induced nitro-oxidative stress (Paradiso *et al*., 2016). *A. thaliana* plant cultures have been previously used to characterize the Cd-induced oxidative stress and to quantify the associated H_2_O_2_ and NO production (De Michele *et al*., 2009). Moreover, since Hg has limited mobility within the plant (Viswanathan and Nagella, 2026), cell suspensions may guarantee higher homogeneity.

Therefore, in this study we used *A. thaliana* cell suspension cultures to investigate the Hg-induced nitro-oxidative cascade, with the aims of: (i) evaluating the effect of Hg-induced toxicity and its effect on cell viability, (ii) analysing the production dynamics of O_2_^·-^, H_2_O_2_, NO, and ONOO^-^, and (iii) dissecting the mechanisms underlying this cascade using scavengers.

## 2. Materials and methods

### 2.1 Plant material and growth conditions

*A. thaliana* (ecotype Landsberg *erecta*) suspension cell cultures were established from solid calli derived from hypocotyl explants of young plantlets. 0.8 ml of packed cell volume was inoculated every seven days in 100 mL Erlenmeyer flasks containing 30 ml of AT3 medium (Desikan *et al*., 1996) on a rotary shaker (80 rpm) at 25 °C, with a 16 h light / 8 h dark photoperiod. Three-day old subcultures were treated with filter-sterilized mercury chloride (HgCl_2_) 10 mM solution at final concentrations of 10 µM, 30 µM, and 50 µM. For negative control water was added instead of HgCl_2_. In the time occurring between ROS/RNS measurements, cell subcultures were maintained under the above-described standard conditions.

### 2.2 Evaluation of cell death and oxidative signaling modulation

For each measurement, 2 ml of subculture were deposited in 12-well polypropylene plate (Greiner) and pH was adjusted to 7.5 with 20 µL of 10 mM Tris buffer. Fresh fluorescent probes were added at each measured time point. Plates were then incubated in the dark on rotary shaker (30 rpm) at 25 °C for 30 minutes before the measurement. All fluorescence measurements were performed using a Bio Tek Synergy™ H4 Hybrid Multi-Mode Microplate Reader. To ensure fluorescence uniformity, each well was scanned at 21 different points and the average value was calculated.

Cell death was measured by monitoring propidium iodide (PI) (AppliChem) fluorescence. PI from a 0.5 mM stock solution was added to the subcultures to reach a final concentration of 2.5 µM. Fluorescence excitation (λ_ex_) and emission (λ_em_) wavelengths were fixed at 536 nm and 617 nm, respectively. To normalize fluorescence data, cell death values were expressed as a percentage of a positive control representing 100% mortality. Control consisted of cell aliquots from the same subculture boiled for five minutes. The percentage of cell death was calculated as the ratio between the fluorescence of the treated samples and that of the boiled cells.

O_2_^·-^ fluorescence was detected with the dihydroethidium (DHE) probe (Cayman Chemical) (λ_ex_ = 518 nm, λ_em_ = 605 nm).

H_2_O_2_ production was monitored via 2,7-dichlorodihydrofluorescein diacetate (H_2_DCF-DA) fluorescent probe (Cayman Chemical) (λ_ex_ = 495 nm, λ_em_ = 525 nm).

NO production was measured via 4,5-diaminofluorescein (DAF-2) fluorescent probe (Cayman Chemical) (λ_ex_ = 495 nm, λ_em_ = 515 nm).

Finally, ONOO^-^ was quantified with the aminophenyl fluorescein (APF) probe (Cayman Chemical) (λ_ex_ = 495 nm, λ_em_ = 515 nm).

All ROS/RNS dyes were prepared as a 10 mM stock solution in DMSO and then added to the subcultures to reach a working concentration of 10 µM, with the exception of DAF-2 that was prepared as a 5 mM stock solution in DMSO and added to a working concentration of 2.5 µM.

### 2.3 Modulation of ROS and RNS levels

To better understand the functional involvement of ROS and RNS species, cell subcultures were treated 1h prior to the HgCl_2_ induced stress with broad-spectrum and specific scavengers.

Ascorbic acid (Sigma-Aldrich) 1 mM, from a 50 mM stock solution, was used as broad-spectrum scavenger, acting as an electron donor on several reactive species. Furthermore, ascorbate reduces H_2_O_2_ by serving as substrate for ascorbate peroxidase.

4-Hydroxy-TEMPO (tempol) (Sigma-Aldrich) 1 mM, from a 1 M stock solution, was used as superoxide dismutase (SOD) mimetic by catalysing O_2_^.-^ dismutation.

Each treatment and the related ROS/RNS quantification were performed in triplicate.

### 2.4 Statistical analysis

To evaluate the dose- and time-dependent effects of HgCl_2_ on cell mortality, statistical significance was determined using two-way ANOVA on mortality percentages, followed by Dunnett’s post-hoc test for comparisons against the untreated control at each time point. To maximize statistical power, all available biological replicates, including Hg- and scavenger-free control groups from scavenger measurements, were included into the analysis.

For ROS and RNS accumulation, fluorescence values were first normalized as fold-change (FC) relative to the mean of untreated Hg- and scavenger-free controls within the same session and time point. Then, statistical significance of dose- and time-dependent response was determined by two-way ANOVA of log(FC) values to stabilise variance, followed by Dunnett’s post-hoc test for comparison with the untreated control at the same time point. As described for cell mortality, all biological control replicates, including those from control groups of scavenger assays, were used.

For ascorbate and tempol experiments, FC in Hg+scavenger and in scavenger-alone (Control+Scavenger) samples were normalized on the Hg- and scavenger-free control group within the same session and time point. At each dose and time point, statistical significance of the scavenger effect was assessed by comparing Hg+scavenger FC against the pooled Hg-alone FC described above, using Welch’s t-test.

To investigate the temporal relationship between ROS/RNS accumulation and cell death, peak log(FC) values of each ROS/RNS species at their respective time of maximum accumulation were correlated with the peak log(FC) of cell death using Pearson’s correlation coefficient (r). Relationships across the full-time course, between ROS/RNS species and cell death and between ROS/RNS species themselves, were further assessed by log-log linear regression, with the coefficient of determination (R^2^) reported.

Unless otherwise specified, data are expressed as mean ± standard error of the mean (SEM), and p < 0.05 was considered statistically significant.

All experimental data were analysed with R (4.3.2).

## 3. Results

### 3.1 Effect of mercury on viability of *A. thaliana* cells

To evaluate cell viability after Hg treatment, *A. thaliana* cell cultures were exposed to increasing HgCl_2_ concentrations (10 µM, 30 µM, and 50 µM). Cell mortality was measured at 6, 24, and 48h post-treatment.

Statistical analysis revealed a dose- and time-dependent cytotoxic effect. Control cell cultures showed a low and constant basal mortality rate, ranging from 8.2% to 12.1%. Mortality of cell cultures exposed to 10 µM HgCl_2_ was not statistically different from that of controls at any time point. In contrast, cells exposed to 30 and 50 µM HgCl_2_ showed a significant increase in cell mortality. After 6h, mortality reached 29.2% and 37.3% for the 30 and 50 µM HgCl_2_ exposed cells, respectively. The cytotoxic effect peaked between 24 and 48h post-treatment. For the 30 µM group, half of the cells died already at 24h. The 50 µM dose induced a more enhanced response, reaching mortality rates of 79.4% and 90.4% at 24 and 48h, respectively. (Figure 1; Supplementary Table S1).

**Figure 1.**
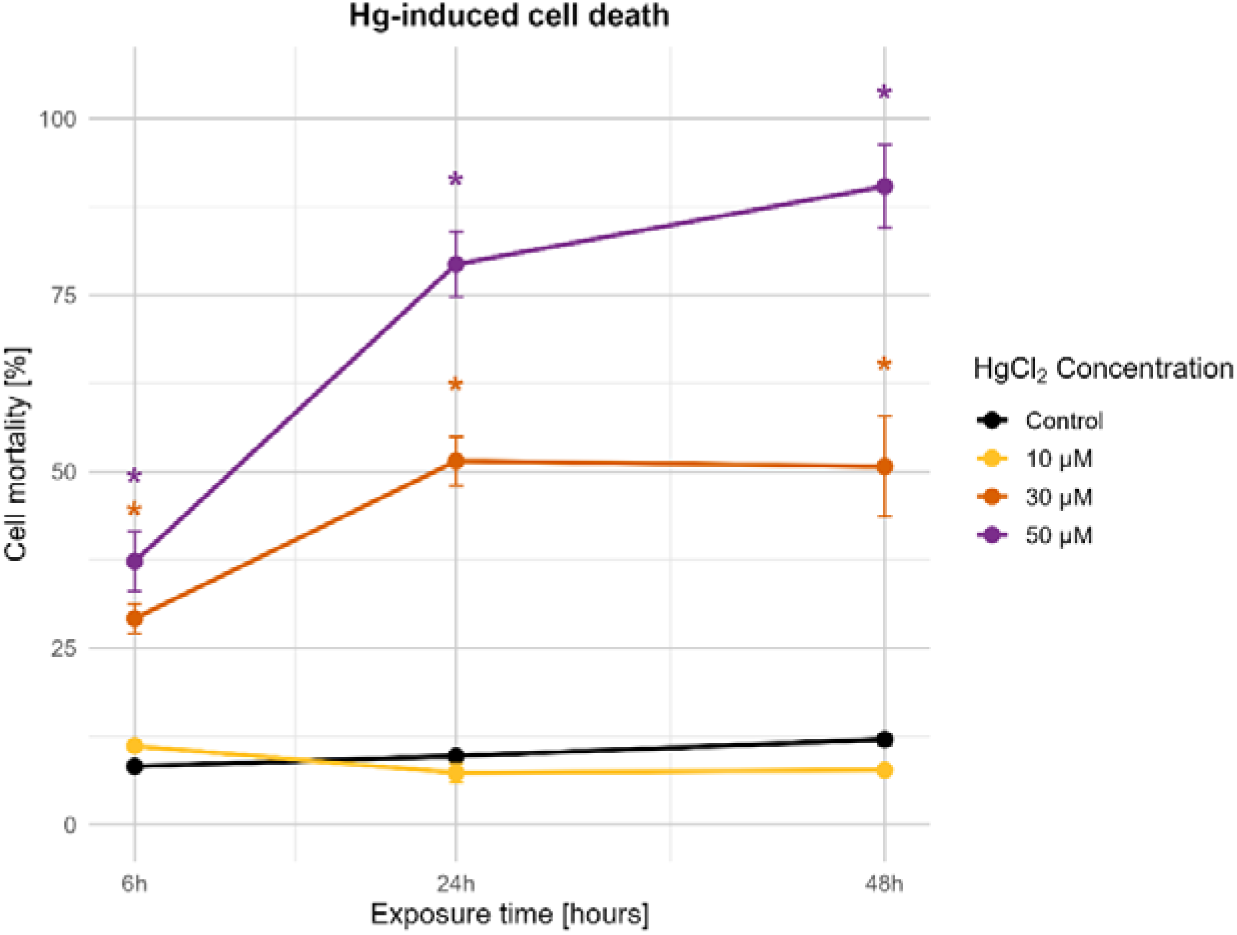
Time-course of Hg-induced mortality in *A. thaliana* cell cultures. Exposure time in hours is reported on the x-axis, while cell mortality percentage is shown on the y-axis. Dots represent the mean of biological replicates for each condition; error bars indicate the SEM. Asterisks indicate statistical significance against the untreated control at the same time point, as assessed by two-way ANOVA followed by Dunnett’s post-hoc test (p < 0.05).

### 3.2 Mercury-induced ROS and RNS production

To dissect the oxidative signalling pathway, we analysed the production of four different ROS and RNS species after exposure to the same HgCl_2_ concentrations. For all species a dose- and time-dependent response was observed.

Fluorescence measurements of the DHE probe revealed an early increase in O_2_^.-^ levels, with statistically significant differences starting at 2h for cells treated with both 30 and 50 µM HgCl_2_. Hg-induced O_2_^.-^ accumulation reached maximum FC values at 48h with the 30 µM and 50 µM groups being 4.7- and 7.0-fold higher than control (Figure 2A). As observed for cell viability, 10 µM treatment did not show statistically significant differences from control at any time point (Supplementary Table S2).

**Figure 2.**
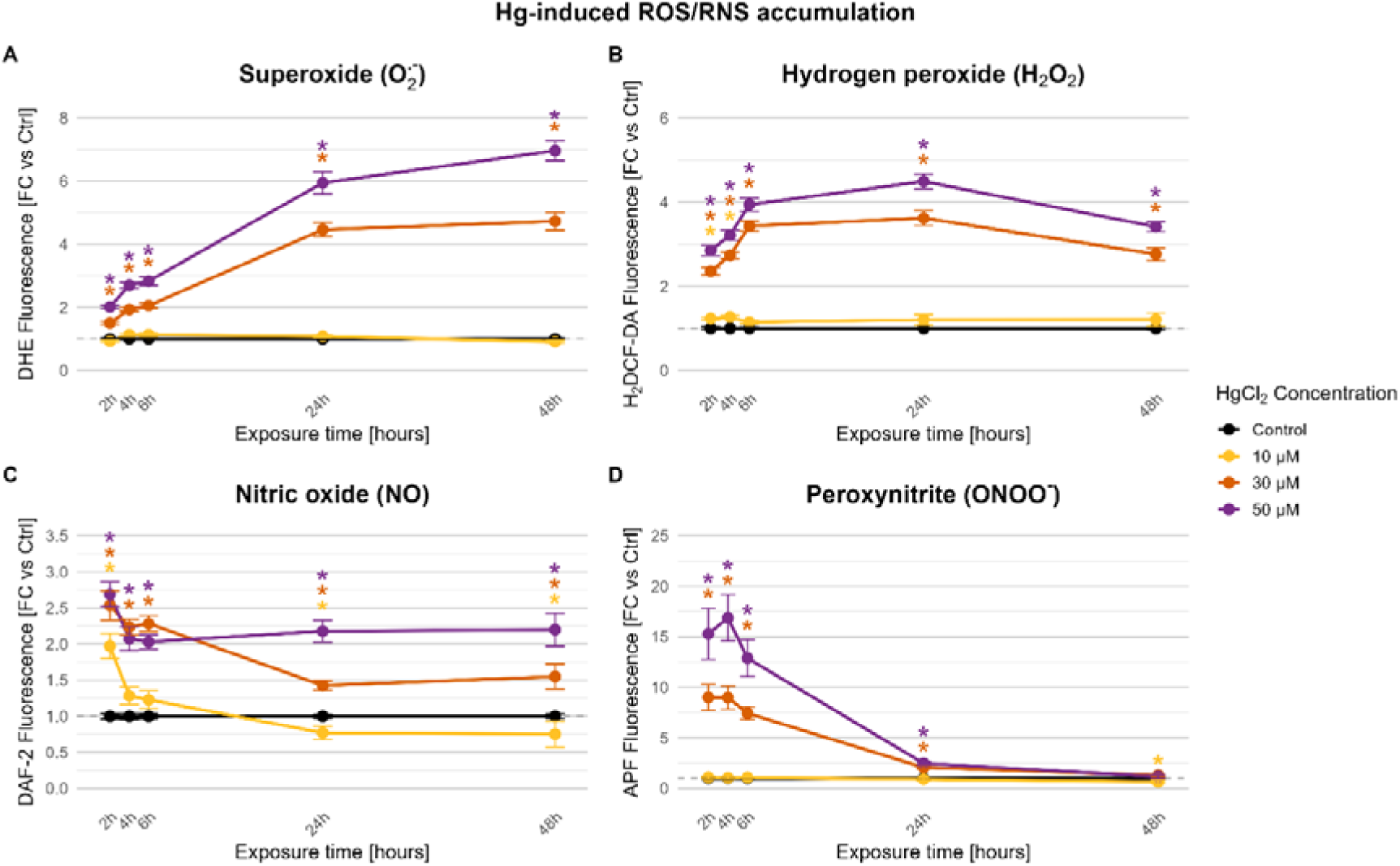
Time-course fold changes (FC) ratios of ROS and RNS accumulation in *A. thaliana* cell cultures for: (A) superoxide (O_2_^•-^), (B) hydrogen peroxide (H_2_O_2_), (C) nitric oxide (NO), and (D) peroxynitrite (ONOO^-^). On the x-axis the exposure time is reported, while mean FC is reported on the y-axis. The dashed line indicates FC = 1, i.e. the untreated control. Dots represent the mean of the ratios for each replicate to its internal control, while error bars indicate the SEM. Asterisks indicate statistical significance against the untreated control at the same time point, as assessed by two-way ANOVA on log-transformed FC followed by Dunnett’s post-hoc test (p < 0.05).

A similar trend was observed for H_2_O_2_ levels. The H_2_DCF-DA probe revealed significant differences for the 30 and 50 µM doses as early as 2h. H_2_O_2_ accumulation reached its maximum at 24h, with values 3.6-fold (30 µM) and 4.5-fold (50 µM) higher than control, before starting to subside at 48h (Figure 2B). Furthermore, 10 µM HgCl_2_ induced a small but significant effect, compared to control group, after 2 and 4h, with no significant effect at later time points (Supplementary Table S2).

NO levels exhibited a distinct kinetic profile compared to O_2_^.-^, and H_2_O_2_, with an early peak in the first hours after exposure to Hg for all concentrations (Figure 2C). FC values peaked at 2h, reaching 2.0, 2.5 and 2.7 for the 10, 30 and 50 µM doses, respectively. After the 2h peak, NO decreased at levels similar or lower than control in cells treated with 10 µM HgCl_2_. At higher Hg concentrations, NO decreased after the initial peak, but maintained at higher levels than control cells, around 1.5 and 2.2 FC for the 30 and 50 µM doses, respectively.

A markedly different trend was observed for ONOO^-^. This RNS species exhibited the most pronounced accumulation among all analysed reactive species. For both 30 and 50 µM HgCl_2_ treatments, the highest ONOO^-^ levels were observed between 2 and 4h after the treatment. At 4h, ONOO^-^ accumulation was 9.0-fold- and 16.9-fold higher than the control for the 30 and 50 µM HgCl_2_ treatments, respectively (Figure 2D). At 6h, ONOO^-^ levels slightly declined but remained statistically different compared to control. A massive decrease was observed at 24h, but ONOO^-^ levels remained statistically different from control group for both doses. The 10 µM HgCl_2_ treated group was not statistically different from control at any time point, except at 48h (Supplementary Table S2).

### 3.3 Temporal dynamics and correlation among cell death and ROS/RNS accumulation

The death rate and ROS/RNS accumulation in cells treated with the lethal doses of Hg, 30 and 50 µM, showed distinct kinetic profiles. Among the reactive species NO and ONOO^-^ peaked earliest, at 2 and 4h, respectively. Despite being significantly different already at early time points, the two ROS, O_2_^·-^ and H_2_O_2_, reached maximum accumulation at 48 and 24h, respectively. Cell death peaked at 24h for the 30 µM dose after which reached a plateau, while the 50 µM dose peaked at 48h (Figure 3A-B).

**Figure 3.**
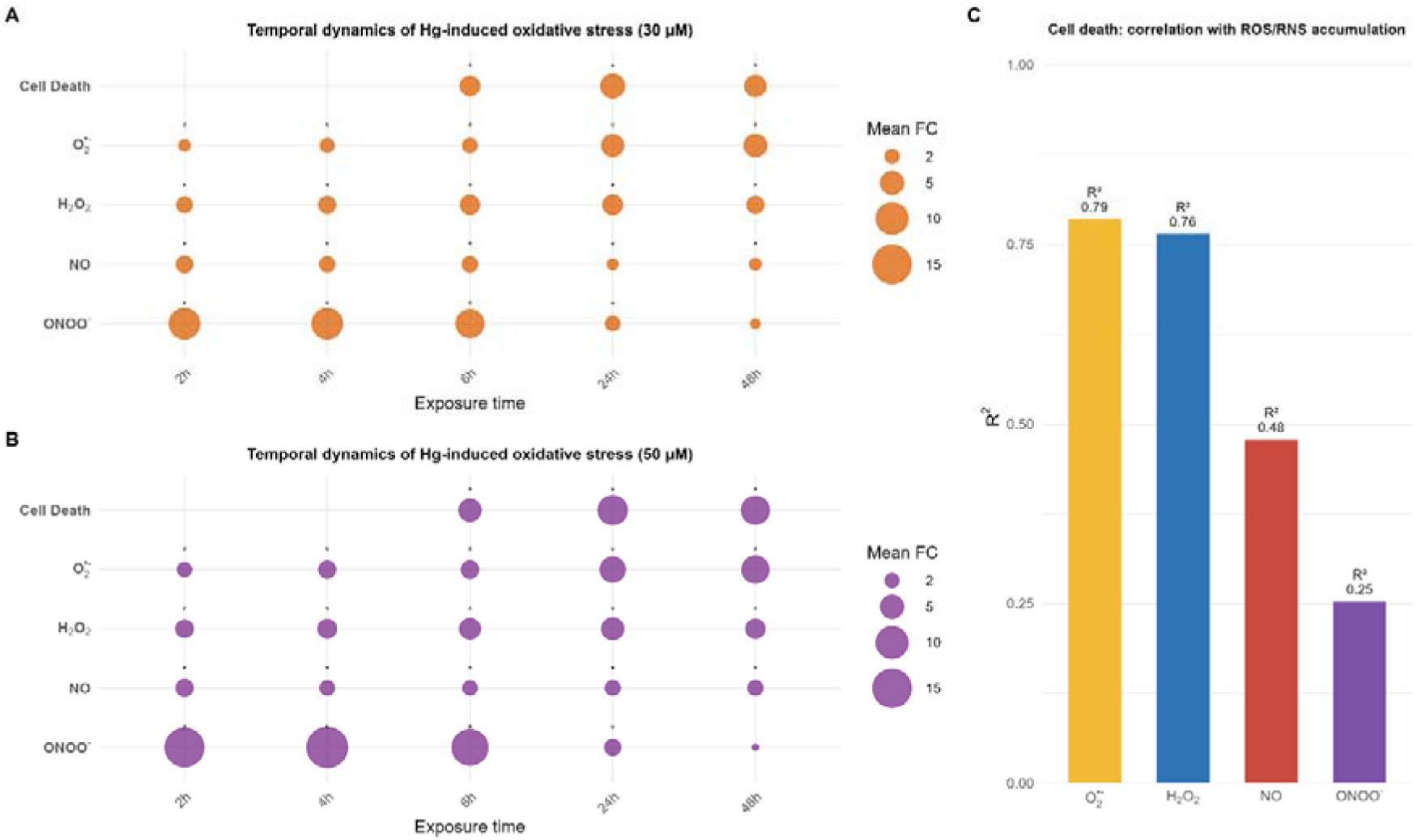
Temporal dynamics of Hg-induced oxidative stress and ROS/RNS association with cell death. Temporal dynamics of Hg-induced oxidative stress markers in *A. thaliana* cell cultures at 30 µM (A) and 50 µM (B). Bubble size represents the mean fold-change relative to untreated control for each biological marker at each exposure time point; asterisks indicate statistical significance against the untreated control at the same time point, as assessed by two-way ANOVA on log-transformed FC followed by Dunnett’s post-hoc test (p < 0.05). (C) Correlation (R², log-log linear models) between each ROS/RNS and cell death across the full-time course.

To investigate if the temporal dissociation among biological markers might describe a potential relationship with cell death, the peak log(FC) of each analysed ROS/RNS species in Hg-treated cells was correlated with the peak log(FC) of cell death which was observed at 24h after the treatment. All reactive species showed high to very high correlation values, with the higher correlations observed for the ROS species (Supplementary Figure S1). However, when evaluating the correlation across the full experimental time course, O_2_^·-^ showed the highest R^2^ with cell death (0.79), followed by H_2_O_2_ (0.76). Correlation among cell death and RNS was instead lower: 0.48 for NO and 0.25 for ONOO^-^ (Figure 3C). Furthermore, combining two or more ROS/RNS species did not substantially improve the ability to predict cell death compared to the best-performing single marker for each combination, with R^2^ increasing by no more than 0.06 (Supplementary Figure S2).

The correlation among the individual ROS/RNS species was also examined across the full-time course. All six pairwise comparisons showed significant moderate to very high positive correlations, ranging from 0.45 to 0.83. Among all possible pairs, the highest correlation was observed between O_2_^·-^ and H_2_O_2_, consistent with the dismutation of O_2_^·-^ into H_2_O_2_. However, the strong association between the two ROS, together with their comparable correlation with cell death, did not allow to distinguish their individual contribution (Supplementary Figure S3).

### 3.4 Functional validation of mercury-induced ROS and RNS in Oxidative Stress

To dissect the individual contribution of ROS to Hg-induced toxicity, the effects of ascorbate, a broad-spectrum antioxidant, and tempol, a SOD mimetic, on cell death and ROS/RNS accumulation were evaluated.

Ascorbate treatment effectively reduced Hg-induced cell death at all time points. After 6h cell death went from 29.2% to 9.2% and from 37.3% to 7.7%, for 30 and 50 µM doses, respectively (Supplementary Table S1; Supplementary Table S3). At 24h, the protective effect was more marked, especially for the 50 µM group which went from 79.4% to 14.7%, while the 30 µM group went from 51.5% to 17.1% (Figure 4A). At 48h, ascorbate still reduced cell death, from 50.7% to 28.7% at 30 µM and from 90.4% to 38.0% at 50 µM, but the effect was less pronounced. Furthermore, at 48h, the mortality of cells treated with ascorbate alone was 31.1%, compared with 12.1% in untreated controls, suggesting a potential cytotoxic effect of ascorbate at prolonged exposure times (Supplementary Table S1; Supplementary Table S3).

**Figure 4.**
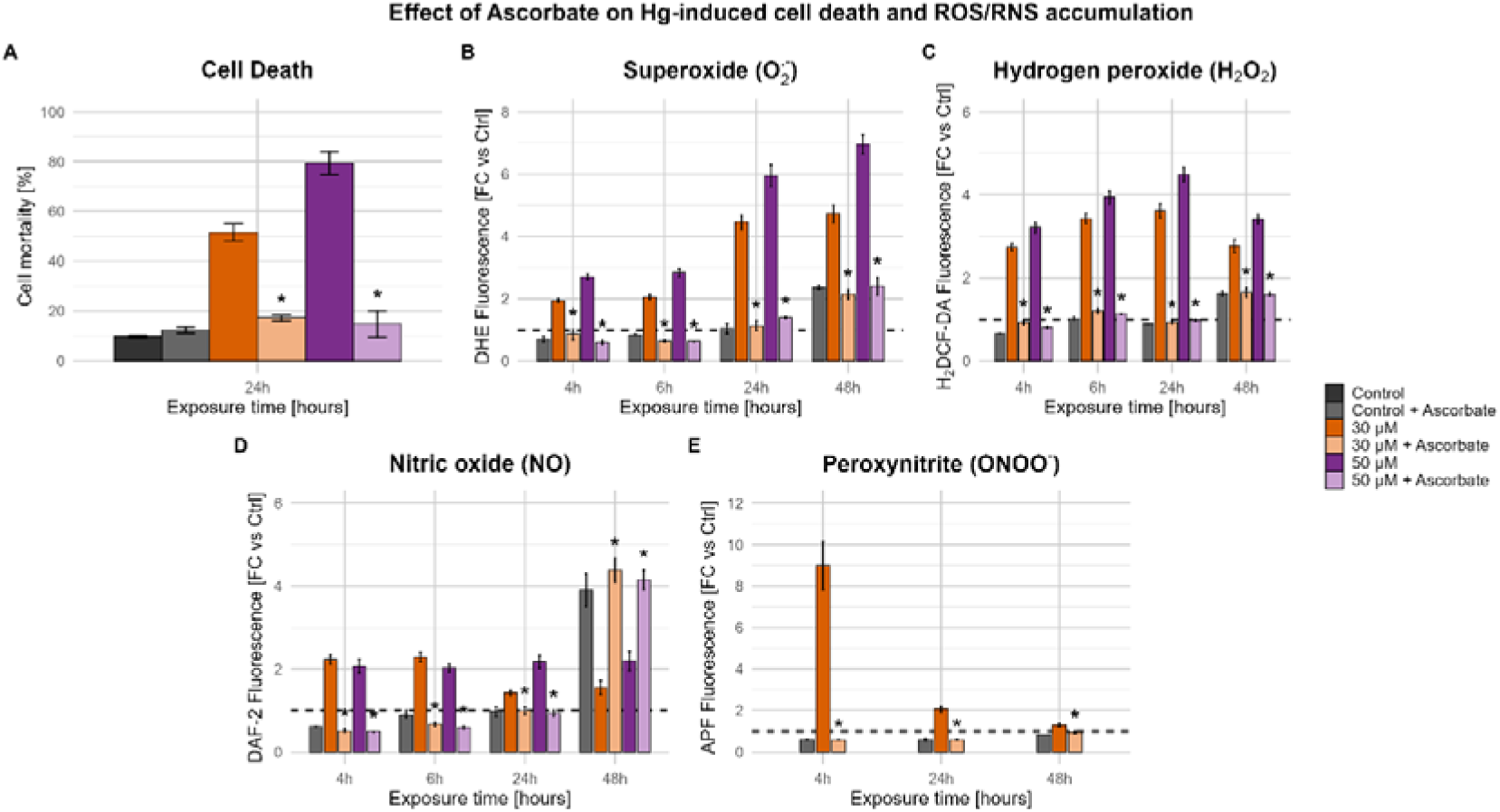
Effect of ascorbate on Hg-induced cell death and ROS/RNS accumulation in *A. thaliana* cell cultures: (A) cell death at 24h, (B) superoxide (O_2_^.-^), (C) hydrogen peroxide (H_2_O_2_), (D) nitric oxide (NO), and (E) peroxynitrite (ONOO^-^). On the x-axis the exposure time is reported, while mean cell mortality (%) (A) or mean fold change (FC) (B-E) is reported on the y-axis. In (B-E), the dashed line indicates the untreated control (FC = 1). Bars represent the mean of biological replicates for each condition. Error bars indicate the SEM. Asterisks indicate a significant difference between cells treated with Hg + ascorbate and with Hg-alone at the same dose and time point, as assessed by Welch’s t-test (p < 0.05).

Regarding O_2_^·-^ accumulation, ascorbate promoted a significant and consistent reduction across all time points and concentrations. During the first 6h, O_2_^·-^ levels were lower than the untreated control baseline, with FC ranging from 0.6 to 0.85. Although O_2_^·-^ FC increased between 24 and 48h in ascorbate-treated cells, levels remained significantly lower than those of Hg-alone treated cells (Figure 4B; Supplementary Table S4). Similarly, ascorbate showed a significant protective effect on H_2_O_2_ accumulation throughout all treatments and time points, with FC of ascorbate-treated samples ranging from 0.81 to 1.6 indicating near-complete restoration of baseline H_2_O_2_ levels up to 24h (Figure 4C; Supplementary Table S4).

Ascorbate treatment promoted a significant reduction of NO levels up to 24h, with FC values ranging from 0.49 to 0.99. However, at 48h, a shift in this trend was observed: although HgCl_2_ exposure alone increased NO production, NO accumulation was higher in ascorbate-treated cells. The FC of Hg- and ascorbate-treated cells was 4.38 and 4.16 for the 30 and 50µM doses, respectively, versus 1.55 and 2.20 in cells treated with Hg-alone. NO accumulation also increased in cells treated with ascorbate alone compared with the untreated control (FC 3.91). These results are in agreement with the reduced protective effect of ascorbate on cell death at prolonged exposure times (Figure 4D; Supplementary Table S2; Supplementary Table S4).

For ONOO^-^, ascorbate data were available only for the 30 µM dose. At 4h, ascorbate strongly reduced ONOO^-^ levels: the FC of Hg- and ascorbate-treated cells was 0.57, versus 8.99 in cells treated with Hg alone. The reduction remained marked at 24h (FC from 2.06 to 0.58) and was more modest at 48h (from 1.29 to 0.96), as ONOO^-^ accumulation in Hg-alone treated cells declined at later time points (Figure 4E; Supplementary Table S2; Supplementary Table S4). Overall, ascorbate reduced cell death, accompanied by a decrease of all four ROS/RNS up to 24h, whereas these effects were attenuated or lost at 48h.

To evaluate the impact of O_2_^·-^-driven signaling, the effect of the SOD mimetic tempol was assessed.

In contrast to ascorbate, tempol treatment did not reduce Hg-induced cell death at any time point or dose. At 6h cell mortality was similar to that of cells treated with Hg-alone. However, cell death rate in Hg- and tempol-treated cells increased at 24h and 48h when, for the 30 µM dose, the death rate went from 51.5% to 76.6% and from 50.7% to 94.0%, respectively, whereas at 50 µM the increase at 24h was smaller (from 79.4% to 89.0%) (Figure 5A; Supplementary Table S1; Supplementary Table S3).

**Figure 5.**
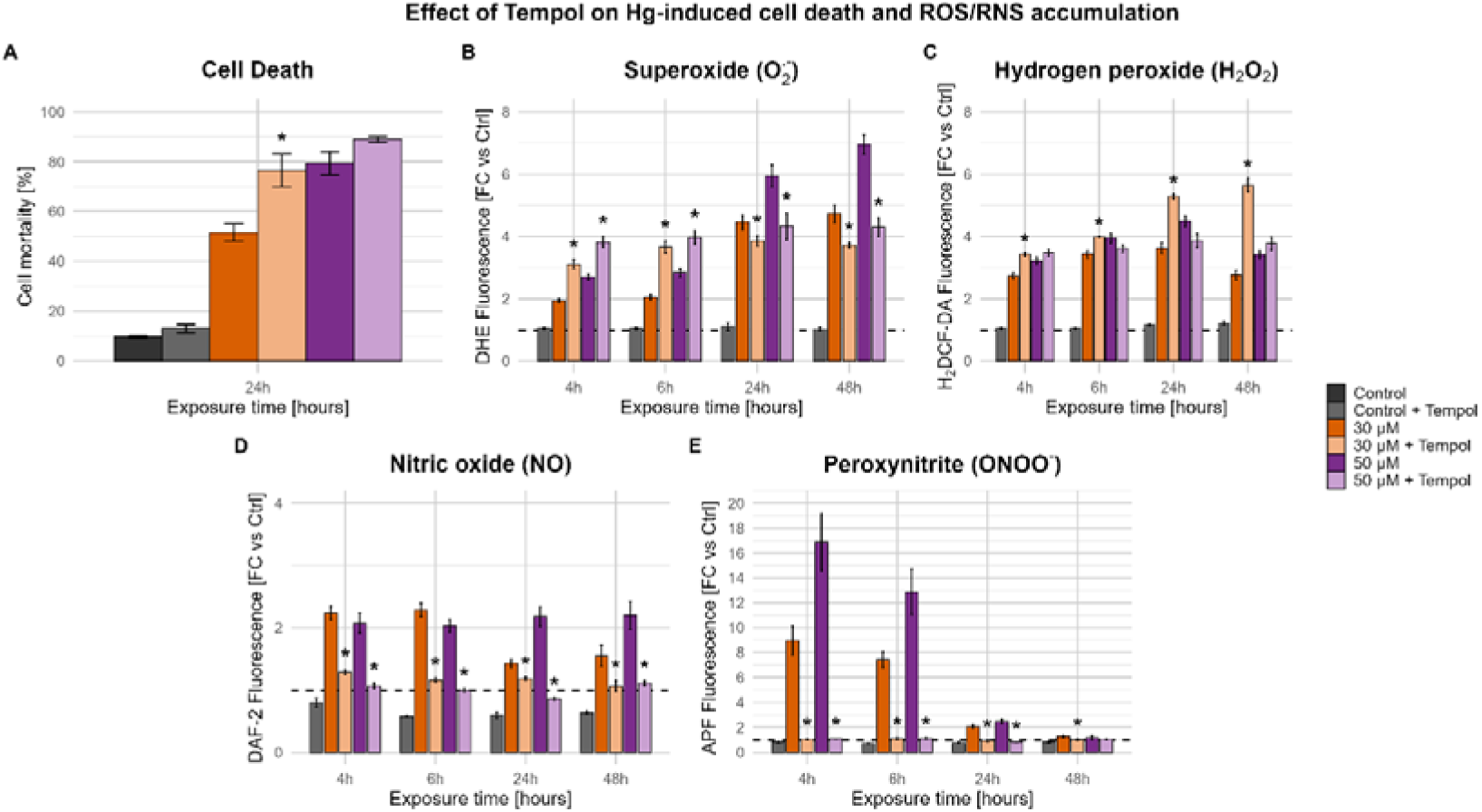
Effect of tempol on Hg-induced cell death and ROS/RNS accumulation in *A. thaliana cell cultures*: (A) cell death at 24h, (B) superoxide (O_2_^.-^), (C) hydrogen peroxide (H_2_O_2_), (D) nitric oxide (NO), and (E) peroxynitrite (ONOO^-^). On the x-axis the exposure time is reported, while mean cell mortality (%) (A) or mean fold change (FC) (B-E) is reported on the y-axis. In (B-E), the dashed line indicates the untreated control (FC = 1). Bars represent the mean of biological replicates for each condition. Error bars indicate the SEM. Asterisks indicate a significant difference between cells treated with Hg + tempol and with Hg-alone at the same dose and time point, as assessed by Welch’s t-test (p < 0.05).

Regarding O_2_^·-^, tempol exhibited a complex time-dependent response. At 4-6h, the combination of tempol and Hg amplified DHE fluorescence compared to Hg-alone treated cells. However, a shift in O_2_^·-^ levels was observed at later time points where tempol significantly reduced O_2_^·-^ accumulation at both doses, with FC of Hg- and tempol-treated cells significantly lower than Hg-alone treated cells. Tempol alone did not alter the DHE signal at any time point compared with untreated controls (FC 1.03–1.11) (Figure 5B; Supplementary Table S4).

For H_2_O_2_, tempol did not exhibit effective scavenging effect. FC of tempol treated samples ranged from slight reduction to marked amplification of H_2_DCF-DA fluorescence compared to cells treated with Hg alone, with a significant amplification at all time points at 30 µM and no clear difference at 50 µM (Figure 5C; Supplementary Table S4).

Interestingly, tempol consistently reduced NO accumulation at all time points and doses, with FC of tempol treated cells significantly lower than FC of Hg-alone treated cells, although tempol-alone treated samples showed lower NO signal compared with untreated controls (Figure 5D; Supplementary Table S4). Finally, tempol demonstrated high and consistent scavenging activity on ONOO^-^. Suppression was near total at every measured time point with FC values of treated samples ranging from 0.82 to 1.13. Although ONOO^-^ levels declined after 24h in Hg-alone treated cells, at the earliest time points accumulation was reduced up to 15-fold. Differences in ONOO^-^ levels were constantly significant except for the 50 µM dose at 48h, where also the Hg-alone treated cells did not show any significant ONOO^-^ accumulation (Figure 5E; Supplementary Table S2; Supplementary Table S4).

When comparing the two scavengers at 30 µM, ascorbate lowered cell death and the accumulation of all ROS/RNS species, with the only exception of NO at 48h (Figure 6). In contrast, tempol, reduced NO and ONOO^-^ at all time points, whereas cell death and H_2_O_2_ were higher than in Hg-alone treated cells, with an increase that became larger over time. O_2_^·-^ showed a biphasic behavior: an early burst at 4 and 6h, with levels higher than in Hg-alone treated cells, followed by a reduction relative to Hg-alone at later time points. Notably, the marked reduction of NO and ONOO^-^ by tempol was not accompanied by a reduction in cell death, whereas the early O_2_^·-^ burst preceded the larger increase in H_2_O_2_ and cell death observed at 24 and 48h.

**Figure 6.**
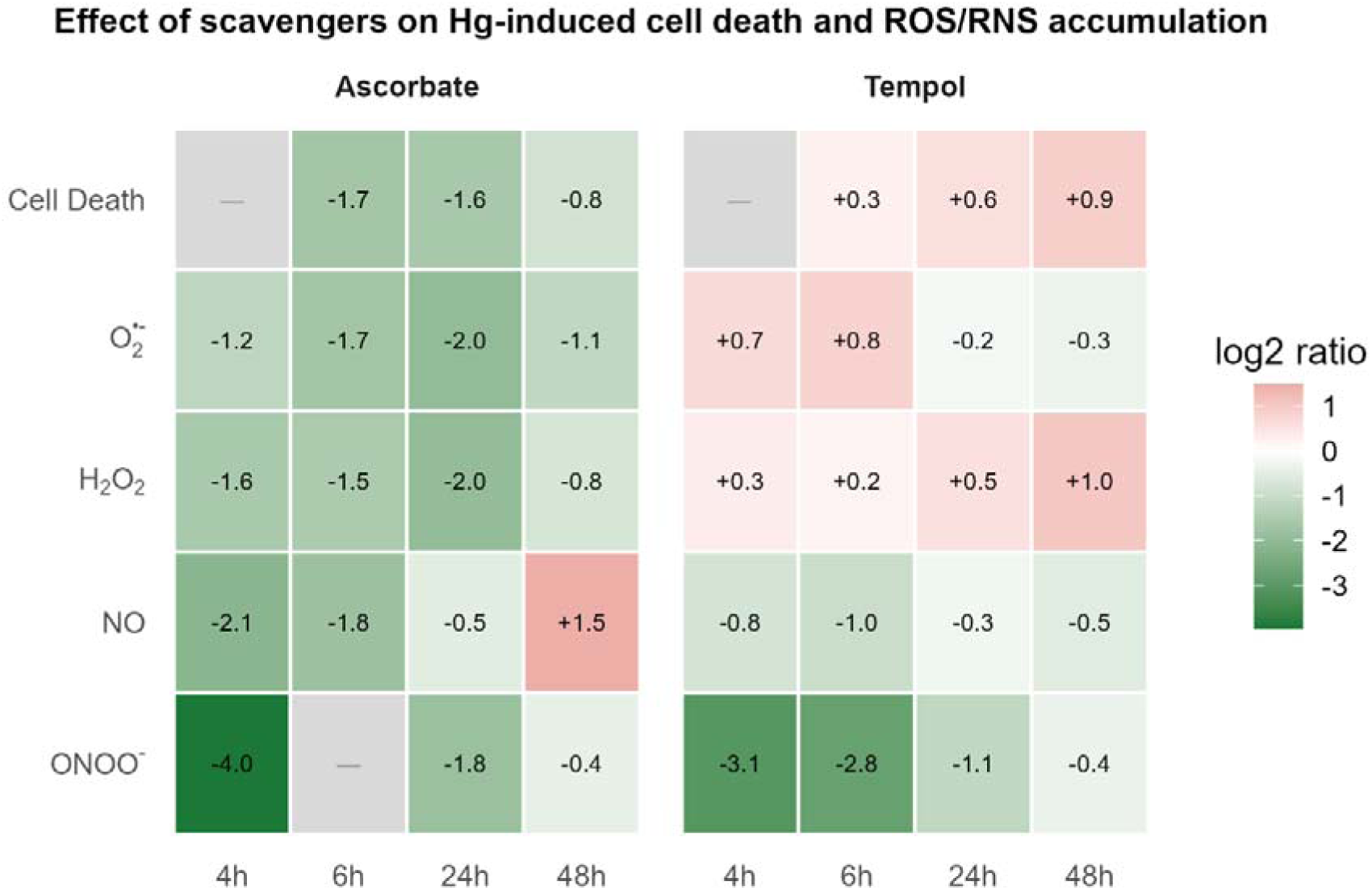
Effect of scavengers on Hg-induced cell death and ROS/RNS accumulation at 30 µM HgCl_2_. Ascorbate is reported on the left, while tempol on the right. Cells indicate the log2 ratio between Hg + scavenger and Hg-alone treated cells at each exposure time point (cell mortality (%) for cell death, FC for ROS/RNS); negative values (green) indicate a reduction and positive values (red) an increase. Hg-alone values are pooled across experiments. Grey cells indicate combinations not measured.

## 4. Discussion

### 4.1 Mercury-induced oxidative stress in *A. thaliana* cells

Mortality of cells treated with 10 µM HgCl_2_ was not different from control at any time point, maintaining at a physiological rate around 10% as observed frequently in other studies employing the same cell line (Carimi *et al*., 2004, 2005; De Michele *et al*., 2009). Cell death rates showed a significant increase at ≥ 30 µM HgCl_2_. These results are in agreement with previous studies where reduced or impaired plant growth was observed in most cases at concentrations of 20–30 µM and above (Viswanathan and Nagella, 2026). However, the threshold concentration for toxicity may vary depending on plant developmental stage at the time of exposure, species, and exposure duration (Viswanathan and Nagella, 2026). Cell death of Hg-treated cells increased abruptly at 24h for both doses. For the 50 µM dose, absolute mortality further increased up to 48h. A similar temporal kinetic was reported by Ortega-Villasante *et al*. (2005) in *M. sativa*, where plants exposed to 30 µM Hg concentration showed an abrupt growth inhibition within the first 24h, which remained largely stable throughout the experiment. In contrast, in the same study a less marked and time-progressive response was observed for Cd, which induces oxidative stress mainly through indirect mechanisms (Cuypers *et al*., 2023), while Hg reacts directly and rapidly with cellular components (Kim *et al*., 2017), potentially explaining its faster kinetic. As observed for cell death, all ROS/RNS species showed a significant dose-dependent response when exposed to 30 or 50 µM HgCl_2_ concentrations, while the 10 µM dose did not show a consistently significant effect for most of the reactive species.

Although previous research has investigated Hg-induced ROS production in plants, the involvement of RNS remains largely unexplored. Furthermore, evaluating these dynamics in whole plants presents methodological challenges due to tissue heterogeneity and restricted dye accessibility. Plant cell suspension systems provide a powerful model to overcome these limitations and untangle ROS/RNS dynamics, as previously demonstrated under Cd toxicity (De Michele *et al*., 2009). To our knowledge, Hg-induced ROS dynamics have not previously been comprehensively characterized in a plant cell suspension system. To date, Hg-induced oxidative stress in plants has primarily been evaluated through markers of oxidative damage and antioxidant responses (Cargnelutti *et al*., 2006; Sobrino-Plata *et al*., 2009). While direct measurements of ROS species, such as O_2_^·-^ and H_2_O_2_, revealed dose-dependent accumulation in *M. sativa* leaves (Zhou *et al*., 2008), a similar H_2_O_2_ response was absent in roots of the same species (Zhou *et al*., 2007).

In *A. thaliana* cell cultures exposed to Cd, H_2_O_2_ accumulated only after 48-72h at higher doses, preceding the onset of cell death by approximately 24h (De Michele *et al*., 2009). In contrast, we observed a rapid rise in H_2_O_2_ as early as 2h post-exposure, reaching a peak at 24h that coincided with the abrupt rise in cell death (Figure 1; Figure 2B). This indicates that Hg triggers substantially faster oxidative stress kinetics compared to Cd, consistent with the more rapid and transient ROS accumulation observed in *M. sativa* seedlings treated with Hg relative to Cd (Ortega-Villasante *et al*., 2007).

Direct measurement of RNS accumulation has not, instead, been previously performed in plants under Hg-induced stress. In our study, NO showed a transient pattern, with an early peak followed by decline with a variable kinetic at later time points (Figure 2C). In De Michele *et al*. (2009), Cd-induced NO accumulation followed a slower kinetic profile, rising during the first 24h and peaking between 24 and 48h. ONOO^-^ has been detected under heavy metal stress in *A. thaliana* peroxisomes exposed to Cd or Pb (Corpas and Barroso, 2014, 2017), and in soybean roots, where a significant increase under Cd was observed only at 48h (Gzyl *et al*., 2016). In contrast, in our study we observed a sharp peak at 2-4h before rapidly declining (Figure 2D). This is in agreement with the ONOO^-^ short half-life (Szabó *et al*., 2007).

Taken together, these results show that Hg-induced oxidative stress leads to a dose-dependent oxidative and nitrosative response in *A. thaliana* cells, where each reactive species displays a different temporal pattern.

### 4.2 Temporal dynamics and hierarchical activation of ROS/RNS species

The different temporal kinetics observed in the four analysed reactive species suggests that ROS and RNS might be driven by hierarchical and/or interconnected activation patterns.

NO was the reactive species with the earliest peak (2h), yet it had the lowest FC compared to the control among all reactive species. This reduced FC may be explained by the broad spectrum of physiological roles covered by NO throughout the whole plant life cycle, from germination to senescence (Beligni and Lamattina, 2000; Mishina *et al*., 2007; Sanz *et al*., 2015). Then, NO accumulation under Hg-induced stress may be partially masked compared to the other reactive species. This hypothesis is consistent with the higher DAF-2 basal fluorescence at 6h in control cells compared to 2h (Supplementary Table S2). Moreover, the early NO increase was only slightly higher at 50 than at 30 µM and was already evident at 10 µM, suggesting that NO may act at low concentrations or that the response, or the probe, saturates rapidly (Figure 2C; Supplementary Table S2).

ONOO^-^ was the second species to reach the FC peak (4h) and showed the most pronounced FC among all analysed biological markers (Figure 2D; Figure 3A-B). ONOO^-^ results from the reaction between O_2_^.-^ and NO (Arasimowicz-Jelonek and Floryszak-Wieczorek, 2011; Sánchez-Vicente *et al*., 2019). Interestingly, O_2_^.-^ levels remained comparatively low during the first 6h while ONOO^-^ reached its maximum FC values at the same time points. This relationship inverted at 24h, when ONOO^-^ sharply declined, while O_2_^.-^ levels rose substantially. The temporal inverse relationship among these two reactive species is consistent with the O_2_^.-^ consumption in its reaction with NO to generate ONOO^-^ during the early phases. H_2_O_2_ peaked at 24h, alongside the increase of O_2_^.-^ levels (Figure 2A-B). This delayed peak is consistent with the formation via the spontaneous or SOD-catalysed dismutation of O_2_^.-^ (Piacenza *et al*., 2022). Finally, O_2_^.-^ was the latest reactive species to reach its peak (48h), once both ONOO^-^ and H_2_O_2_ levels had already declined. This may indicate that O_2_^.-^ accumulates once it is no longer predominantly employed in the generation of downstream reactive species.

### 4.3 Functional dissection identifies superoxide as a candidate early effector of mercury-induced oxidative stress

Across the time course, ROS were stronger predictors of Hg-induced cell death than RNS (R^2^ = 0.76-0.79 vs 0.25-0.48) (Figure 3C). In addition, ONOO^-^ had returned to control levels by 48h, when cell death remained high, in agreement with previous studies showing that ONOO^-^ is not an essential mediator of cell death (Delledonne *et al*., 2001; Romero-Puertas *et al*., 2007). On this basis, the ROS were considered the more likely candidates of Hg-induced toxicity, in line with the Hg-induced accumulation of O_2_^.-^ and H_2_O_2_ and the associated oxidative damage reported in *A. thaliana* seedlings (Kim *et al*., 2017). However, correlation cannot establish causality or discriminate between O_2_^.-^ and H_2_O_2_; we therefore targeted the ROS with scavengers, while NO and ONOO^-^ were measured as readouts.

Ascorbate significantly reduced cell death and lowered all ROS/RNS levels up to 24h. Besides its role as a specific H_2_O_2_ scavenger through ascorbate peroxidase (Del Río, 2015), ascorbate also acts as a direct scavenger for other reactive species (Dubey *et al*., 2014), consistent with its broad effect across O_2_^·-^, NO, and ONOO^-^ (Figure 4B-E, Supplementary Figure S4). However, because of its non-specific antioxidant effect, ascorbate cannot discriminate among the reactive species involved. By 48h the protection effect was attenuated: mortality, O_2_^·-^, and NO signals were also elevated in the ascorbate-alone control relative to the untreated control, and Hg- and ascorbate-treated cells displayed higher NO signals than Hg-alone cells at the same dose, pointing towards a cytotoxic effect of ascorbate at prolonged exposure.

In contrast to ascorbate, tempol strongly lowered both RNS signals, yet did not protect against cell death, which instead markedly increased at 24-48h (Figure 5A, D-E). This is consistent with previous reports where ONOO^-^ suppression alone did not rescue cell viability (Delledonne *et al*., 2001) and indicates that neither RNS is a necessary mediator of Hg-induced cell death. H_2_O_2_ levels in tempol-treated samples remained significantly elevated throughout the time course at 30 µM, with no clear effect at 50 µM (Figure 5C). O_2_^·-^ instead showed a biphasic pattern: for both doses, levels were higher than in Hg-alone cells at 4-6h, unexpectedly for a compound acting as a SOD mimetic, before the trend reversed at later time points (Figure 5B).

As observed for O_2_^·-^ and ONOO^-^ temporal dynamics (Figure 2A, D), at early time points O_2_^·-^ was low while ONOO^-^ reached its peak, before inverting at 24h; this trend is consistent with the early consumption of O_2_^·-^ in the reaction with NO. Indeed, in plants, NO acts as a direct quencher of O_2_^·-^ under heavy metal-induced stress (Demecsová and Tamás, 2019). Its reaction with O_2_^·-^ is faster than SOD-catalysed dismutation and, at high NO levels, NO can outcompete SOD (Radi, 2018; Karpinska and Foyer, 2024). More specifically, NO, under Hg-induced stress, protects against O_2_^·-^ accumulation, even when antioxidant enzymes are inhibited, through the formation of ONOO^-^ (Chen *et al*., 2015). With tempol we observed an unexpected reduction in both RNS levels compared to Hg-alone treated samples, bringing NO and ONOO^-^ close to control levels (Figure 5D-E) and thereby potentially removing this route of O_2_^·-^ consumption. The underlying mechanism by which tempol lowers NO remains unclear, and tempol has more broadly been reported to increase, rather than decrease, NO bioavailability in other systems (Wilcox, 2010). However, as a nitroxide, tempol can be converted in oxidising conditions into its oxoammonium cation, which reacts with ONOO^-^ (Bonini *et al*., 2002) and, as shown for other nitroxides, with NO (Goldstein *et al*., 2004). This could have contributed to the lower levels of ONOO^-^ and NO observed with tempol.

Since NO levels remain low, O_2_^.-^ would then be removed only through the slower SOD-dependent routes, endogenous SOD and the SOD-mimetic activity of tempol, which, given its comparatively lower efficacy against O_2_^.-^ (Wilcox, 2010), may not be sufficient to prevent its transient early accumulation (Figure 5B). Tempol alone did not increase O_2_^.-^ in untreated cells (Supplementary Table S4), arguing against a direct pro-oxidant effect, although a Hg-dependent one cannot be excluded (Wilcox, 2010). The later decrease relative to Hg-alone cells is consistent with the O_2_^.-^-lowering effect of tempol reported in other cell types (Thomas and Sharifi, 2012), reflecting its SOD-mimetic dismutation of O_2_^.-^ to H_2_O_2_, and possibly the induction of antioxidant defences (Li *et al*., 2020; Rossetto *et al*., 2024). This pattern was not observed with ascorbate, which also lowered NO but, acting as a broad-spectrum reductant, directly scavenged O_2_^.-^, thereby potentially masking any such effect.

In tempol-treated cells, the early increase in O_2_^.-^ levels preceded the more marked increase in H_2_O_2_ and cell death at 24-48h (Figure 5A-C), consistent with an upstream role of O_2_^.-^ in the cell death process. In De Michele *et al*. (2009), in the same experimental system, NO was identified as a possible signalling modulator of Cd-induced cell death, preceding both H_2_O_2_ accumulation and cell death; moreover, blocking NO synthesis with the NOS inhibitor L-NMMA also reduced H_2_O_2_ accumulation, and the late H_2_O_2_ increase, about 24 h before cell death, was interpreted as part of the degenerative stage rather than as a signalling event. Studies in other plant systems pointed to O_2_^.-^ as a key player in metal-induced toxicity: mitochondrial complex II-derived O_2_^.-^, generated during the first minutes of exposure, was identified as the primary source of Hg toxicity in barley root tips (Tamás and Zelinová, 2017), and, in tobacco cells exposed to Cd, mitochondrial O_2_^.-^ was responsible for most of the toxicity, whereas the preceding H_2_O_2_ wave had a minor role and lipid peroxidation was concomitant with cell death (Garnier *et al*., 2006). These findings are in line with our observations in tempol-treated cells. Taken together, these results identify O_2_^.-^ as a plausible candidate acting as an early effector of Hg-induced cell death in plants.

Additional studies could help to better elucidate the dynamics generated by tempol under Hg-induced stress, particularly the resulting O_2_^.-^ accumulation together with the lowering of NO and ONOO^-^ levels. Further studies could also help to better dissect the individual contribution of H_2_O_2_ from that of O_2_^.-^.

## 5. Conclusions

In this study we aimed to characterize the nitro-oxidative cascade during Hg-induced stress in *A. thaliana* cell cultures. We analysed the time- and dose-dependent response of cell death and of four ROS/RNS species and dissected their kinetics through broad-range and specific scavengers. Our results revealed a hierarchical temporal pattern of ROS/RNS accumulation, with NO being the first reactive species to reach its peak, followed by ONOO^-^, H_2_O_2_, and O_2_^.-^. Through scavenger-based dissection, neither RNS proved to be a necessary mediator of Hg-induced cell death, and O_2_^.-^ emerged as a plausible candidate acting as an early effector. Taken together these results represent one of the first characterizations of the nitro-oxidative cascade during Hg-induced stress in plant cells, providing a foundation for future studies using more targeted approaches to further dissect the mechanisms underlying the Hg-induced oxidative burst.

## Supplementary data

**Figure S1.** Correlation between FC peak of ROS/RNS accumulation and FC peak of cell death.

**Figure S2.** Correlation between each ROS/RNS combination and cell death.

**Figure S3.** Pairwise correlations between ROS/RNS.

**Table S1.** Effect of HgCl_2_ on *A. thaliana* cell viability over time.

**Table S2.** Effect of HgCl_2_ on *A. thaliana* cells of ROS and RNS accumulation over time.

**Table S3.** Effect of ascorbate and tempol on HgCl_2_-induced cell death in *A. thaliana* cells.

**Table S4.** Effect of ascorbate and tempol on HgCl_2_-induced ROS and RNS accumulation in *A. thaliana* cells.

## Author contributions

RDM: conceptualization; FC, RDM: data curation; FC, RDM: formal analysis; DP, RDM: funding acquisition; FM, SF, FLB, RDM: investigation; FC, RDM: methodology; FLB, RDM: project administration; RDM: supervision; FC, RDM: validation; FC: visualization; FC, RDM: writing-original draft; all authors: writing-review and editing.

## Data availability

All data supporting the findings of this study are included in the article and supporting material.

---

**Supplementary Figure S1.**
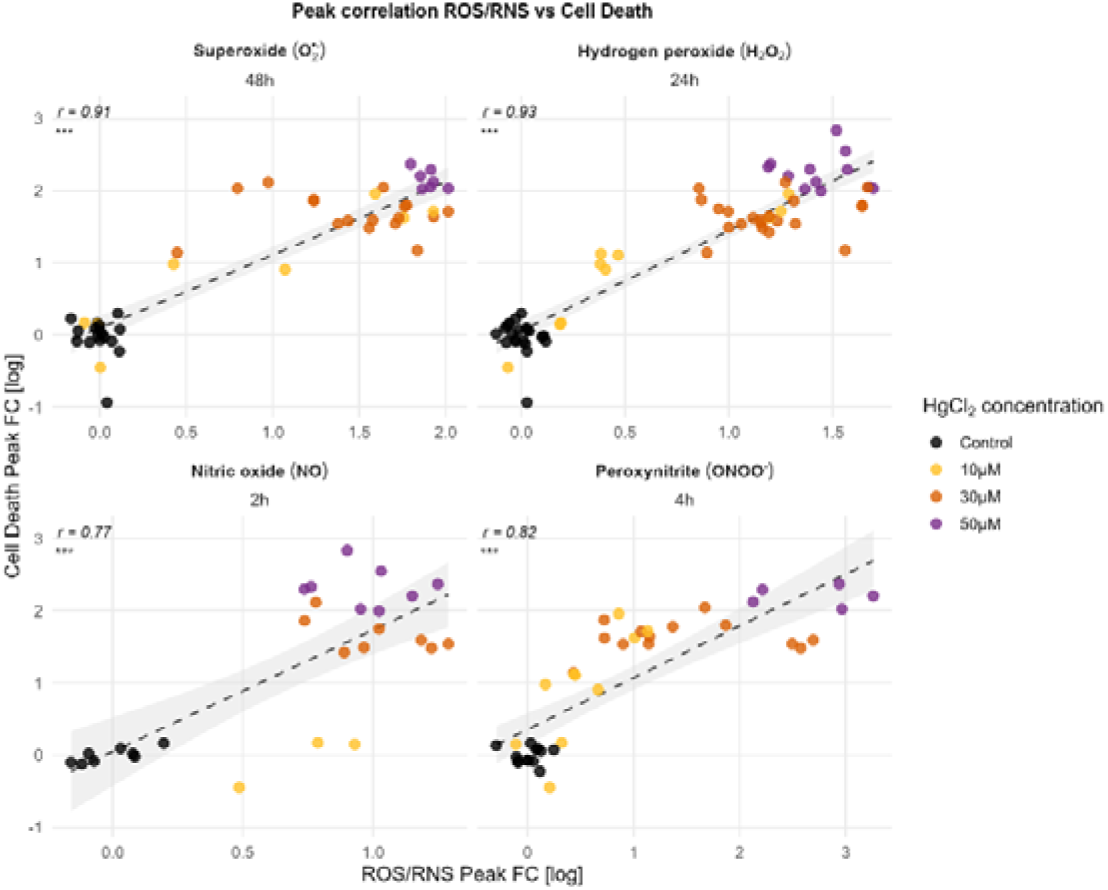
Correlation between FC peak of ROS/RNS accumulation and FC peak of cell death. Each panel shows the fold change (FC) of one marker at its own peak time point: O_2_^.-^ at 48h (A), H_2_O_2_ at 24h (B), NO at 2h (C), and ONOO^-^ at 4h (D) against the FC of cell death at 24h. The dashed line represents the linear regression fit across all doses; the shaded area indicates the 95% confidence interval. For each panel, Pearson’s correlation coefficient (r) was calculated on log(FC) values for both axes, and it is reported with the corresponding p-value.

**Supplementary Figure S2.**
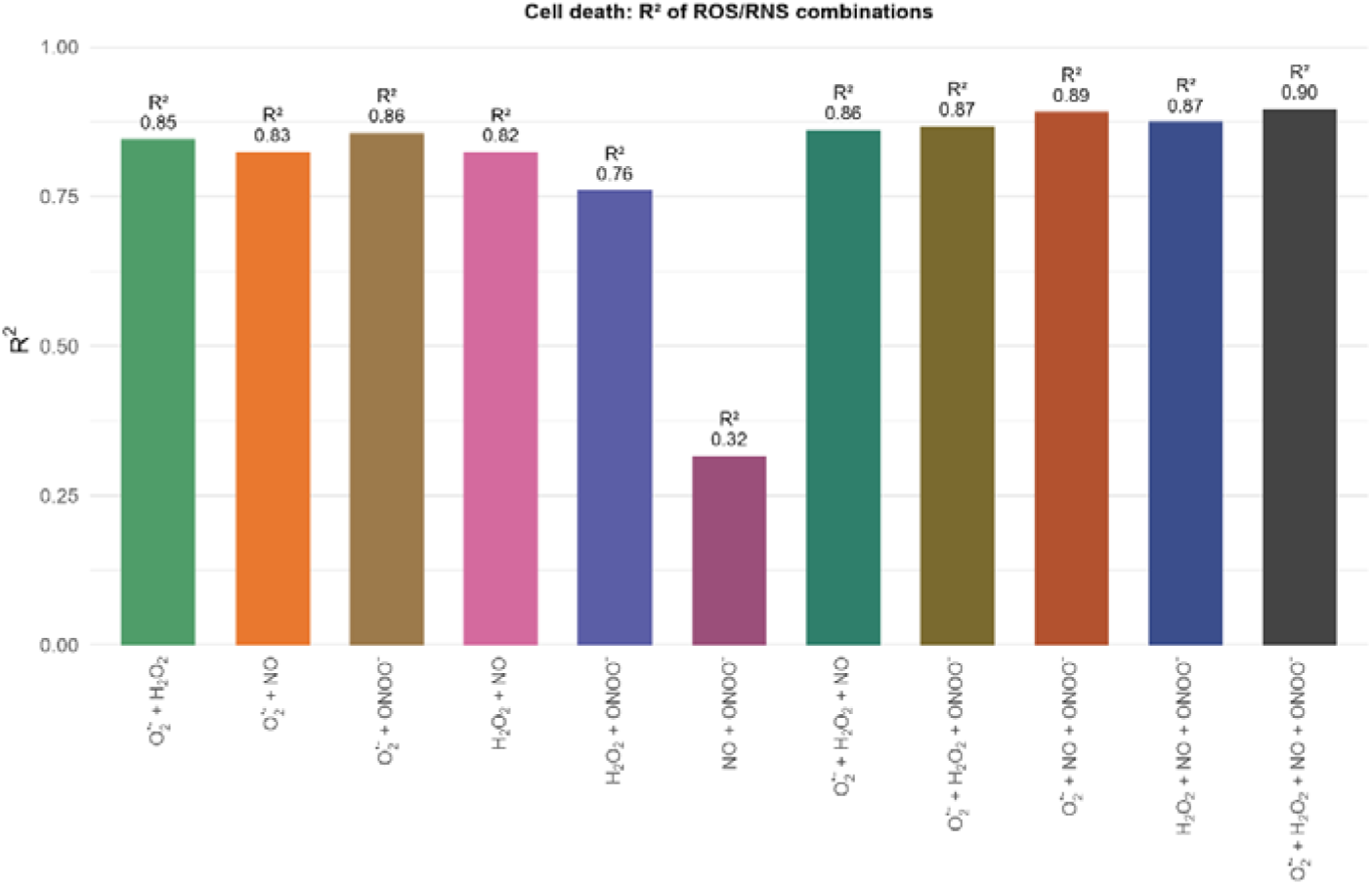
Correlation (R², log-log linear models) between each ROS/RNS combination and cell death across the full-time course.

**Supplementary Figure S3.**
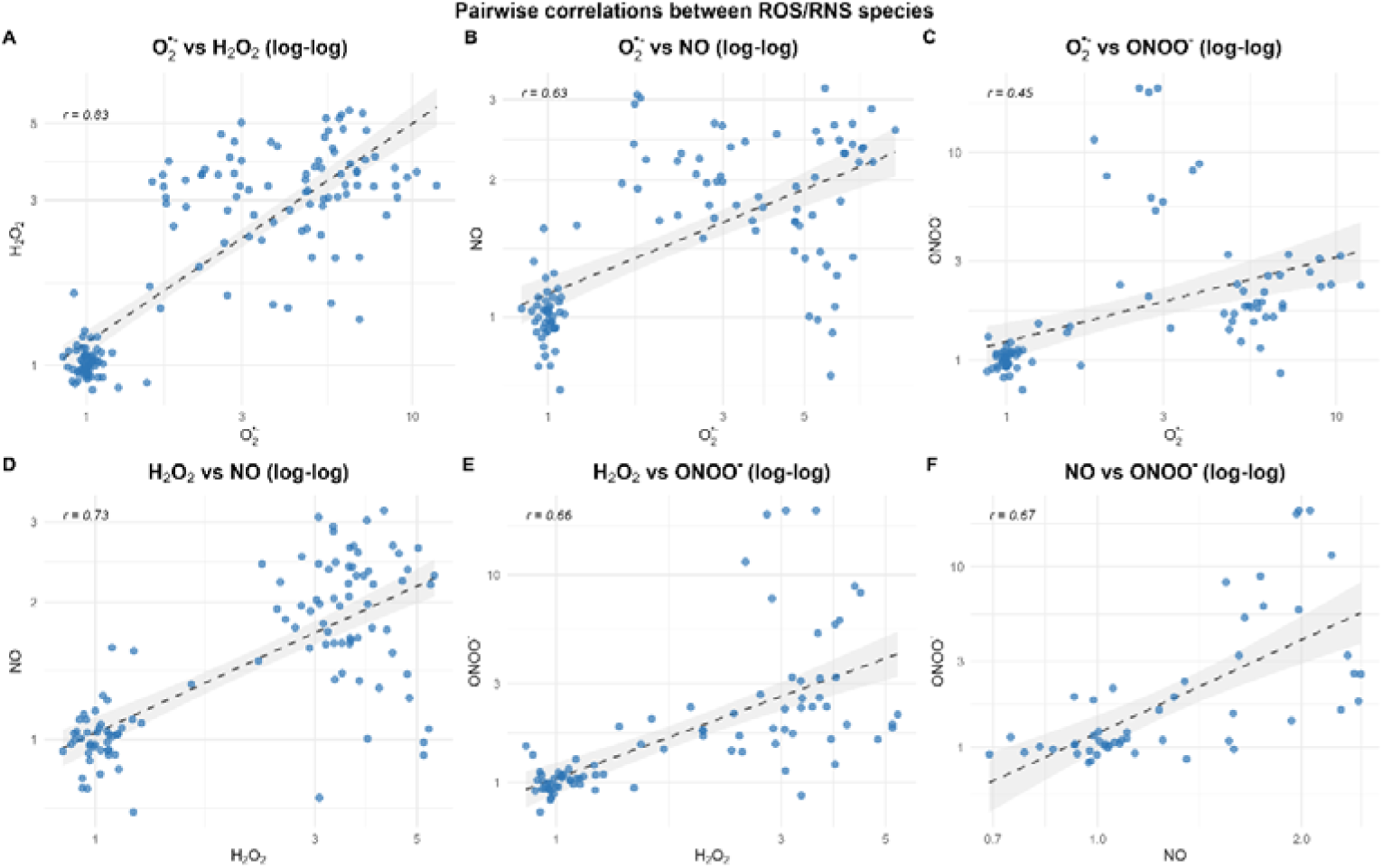
Pairwise correlations between ROS/RNS (fold change vs. control, log-log) across the full-time course. (A-C) O_2_^.-^ vs H_2_O_2_, NO and ONOO^-^; (D, E) H_2_O_2_ vs NO and ONOO^-^; (F) NO vs ONOO^-^. The dashed line represents the linear regression fit across all doses; the shaded area indicates the 95% confidence interval. For each panel, Pearson’s correlation coefficient (r) was calculated on log(FC) values for both axes, and it is reported with the corresponding p-value.

